# *Glomerales* updated: fewer families, more genera, and two new glomerocarpic species from Mexico, *Sclerocystis tamaulipensis* and *Complexispora ferrerae*

**DOI:** 10.64898/2026.11.27.769455

**Authors:** Martin Hassan Polo-Marcial, Sylwia Szczecińska, William Watson-Guido, Javier Isaac de la Fuente, Dora Trejo-Aguilar, Marcos Sánchez-Flores, Jesús García-Jiménez, Dewi Fatmawati, Leonardo Casieri, Franco Magurno

## Abstract

Glomerocarps, truffle-like fruiting bodies, are among the most conspicuous structures formed by arbuscular mycorrhizal fungi (AMF), yet they occur in fewer than 10% of described species. Here we describe two new glomerocarpic taxa from northern and southeastern Mexico, *Complexispora ferrerae* and *Sclerocystis tamaulipensis*, using detailed morphology, SSU-ITS-LSU rDNA (45S) and 45S+RPB1 phylogenies. *Sclerocystis tamaulipensis* is exceptional among AMF in combining two levels of spore organization: compact, radially organized sporocarps enclosed within larger glomerocarps and surrounded by long, paraphysis-like hyphae that confer a macroscopically spongy texture. Phylogenetic analyses, including 45S sequences with extended SSU regions, show that *S. sinuosa* forms a distinct clade from *S*. *coremioides*, the type species of *Sclerocystis*, and *S*. *tamaulipensis*, prompting the recognition of the new genus, *Malacocystis*, to which *S*. *sinuosa* is assigned. Additionally, *Silvaspora multisubtendens* is transferred to the new genus *Tedersoonia*, corresponding to the previously identified environmental lineage *Glomeraceae_gen25*. Finally, our analyses failed to support *Sclerocystaceae* and *Rhizoglomeraceae* as separate families; instead, they form a single, highly supported clade with no resolved internal sister relationships among the genera. We therefore emend *Sclerocystaceae* to encompass *Sclerocystis*, *Rhizoglomus*, *Durabilispora*, *Malacocystis*, *Parvocarpum*, *Silvaspora*, and *Tedersoonia*, adopting a precautionary approach to avoid fragmentation into mostly monogeneric families.

## Introduction

The history of arbuscular mycorrhizal fungal (AMF) taxonomy is deeply rooted in the description of sporocarpic fungi, forming large masses of spores similar to conspicuous fruiting bodies, or sporocarps. The first AMF members to be formally described, *Glomus macrocarpum* and *G. microcarpum*, originally classified within the *Endogonaceae*, were indeed recognized because they formed conspicuous sporocarps in soil, structures large enough to be detected, collected, and characterized morphologically (Tulasne and Tulasne 1845). For much of the following century, sporocarpic species continued to dominate the taxonomic literature, and around them, several morphological concepts were developed and remain fundamental to the taxonomy of arbuscular mycorrhizal fungi (AMF) (Walker 1983; Oehl et al. 2011; Błaszkowski 2012; Jobim et al. 2019; Crossay et al. 2026).

Sporocarpic species *sensu* Gerdemann and Trappe (1974) are defined as forming spores in loose or compact groups. In the present study we adopt the definition *sensu* Gerdemann and Trappe for those small sporocarps that do not fall within the definition of glomerocarp-forming species *sensu* Jobim et al. (2019) and Crossay et al. (2026), characterized by fruiting bodies resembling hypogeous, truffle-like structures with a differentiated peridium and gleba.

Across the *Glomeromycota* as a whole, glomerocarpic species appear to be a minority: out of the 11 orders, 28 families, 66 genera, and 379 species (Goto et al. 2026), only 38 spp. (9.7%) are recognized as glomerocarpic, distributed among the *Acaulosporales* (1 sp.), *Diversisporales* (11 spp.), and *Glomerales* (26 spp.) (Suppl. material 1). Among them, only 17 species have been sequenced, leaving many of them with uncertain taxonomic affiliation (Jobim et al. 2019; Crossay et al. 2026). In the *Glomerales*, glomerocarpic taxa show a patchy distribution, occurring in four out of nine currently recognized families (Suppl. material 1). Similarly, at the generic level, the occurrence of glomerocarp formation is highly uneven. Some genera are known exclusively from glomerocarpic species, such as *Epigeocarpum* in the *Kamienskiaceae* and *Sclerocarpum* in the *Glomeraceae*. In other genera, glomerocarp formation is represented by several species, as in *Rhizoglomus* in the *Rhizoglomeraceae*, whereas in *Dominikia* (*Dominikiaceae*) it is restricted to a single species, *D. glomerocarpica*. *Glomus* (*Glomeraceae*) includes 14 glomerocarpic species, but only one, *G. macrocarpum*, has a taxonomic affiliation confirmed by molecular data.

All the taxa listed above fall within the definition of glomerocarp-forming species *sensu* Jobim et al. (2019) and Crossay et al. (2026). Therefore, species such as *Funneliformis mosseae* (*Funneliformaceae*), producing compact sporocarps but without the differentiated peridium and gleba, or *Sclerocystis* spp., and *Parvocarpum badium*, which produce small organized aggregates with spores arranged around a central hyphal plexus, were not included.

The classification of the *Glomerales* has been substantially reorganized in recent years. First, following phylogenomic analyses, *Glomerales sensu* Schüßler and Walker (2010) were split into the orders *Glomerales* and *Entrophosporales*, with the former remaining only the family *Glomeraceae* (Błaszkowski et al. 2022). Based on SSU–ITS–LSU phylogeny and morphology, da Silva et al. (2024) divided the *Glomeraceae* into five families: *Glomeraceae*, *Septoglomeraceae*, *Sclerocystaceae*, *Kamienskiaceae*, and *Dominikiaceae*. In a subsequent treatment, Oehl et al. (2026) further segregated the *Sclerocystaceae*, elevating some of its constituent genera (*Rhizoglomus*, *Halonatospora* and *Oehlia*) to family rank and retaining only *Sclerocystis*, *Silvaspora*, *Parvocarpum* in the *Sclerocystaceae* (Oehl et al. 2026). Additionally, the monogeneric family *Funneliformaceae* was separated from the *Septoglomeraceae*. Finally, Błaszkowski et al. (2026) described the genus *Durabilispora* as a member of *Rhizoglomeraceae*.

Alongside the taxonomic reorganization of the *Glomeromycota*, there has been growing recognition that many AMF lineages detected through environmental DNA cannot yet be linked to formally described morphospecies (Tedersoo et al. 2024a; Esmaeilzadeh-Salestani et al. 2025; Crossay et al. 2026). These dark fungal taxa represent distinct phylogenetic lineages, but they fall outside the current Code-governed nomenclature because no physical specimen or culture exists to serve as a type (Aime et al. 2026). A recent survey of *Glomeromycota* diversity across the Americas, based on phylogenetic placement of eDNA sequences, recovered three putative novel clades sister to the *Entrophosporaceae*, *Glomeraceae*, and *Archaeosporaceae*, and found that the proportion of sequences that could not be assigned to any family was highest in tropical samples, suggesting that tropical regions harbour a particularly large reservoir of undescribed AMF diversity (Delavaux et al. 2025). The recent proposal of an International Standard to Catalogue Dark Fungal Taxa (ISCDFT) reflects a broader community effort to bring these lineages into a stable taxonomic framework without compromising the Code: the ISCDFT does not compete with the Code but enables the community to catalogue dark fungal taxa and integrate them into fungal classifications while adhering to broadly established principles (Aime et al. 2026).

In this study we examined glomerocarpic specimens collected in northern and southeastern Mexico and identified two previously undescribed taxa within the *Glomerales*. Accordingly, the aims of this study are: (i) to provide detailed morphological descriptions and biogeographic data for the two novel taxa, (ii) to evaluate their placement within the *Glomerales* using 45S rDNA and 45S+RPB1 phylogenies, (iii) to revise the circumscription of the *Sclerocystaceae* considering the currently available species and previously identified environmental lineages, and (iv) to determine whether *Silvaspora multisubtendens* represents a distinct lineage that justifies an independent generic status.

## Materials and Methods

### Origin of study material

Searches for glomerocarps were conducted during the 2024 and 2025 rainy seasons (September–November) in northern and southeastern Mexico, respectively; the search focused on exposed tree roots and leaf litter fragments, following the methodology proposed by Crossay et al. (2026). Glomerocarps provisionally designated as “SS” were isolated from a preserved area of tropical montane cloud forest in the “Reserva de la Biosfera El Cielo” from Tamaulipas, Mexico, by Sánchez-Flores M, for further details on the sampling area, see Crossay et al. (2026). Glomerocarps designated as “GM” were isolated by de Javier Isaac de la Fuente in a semi-evergreen tropical forest from southeastern Mexico (18°34’23.90“N, 88°14’50.26“W, 7 masl), where they were found growing gregariously among the leaf litter. The area has an intermediate subhumid climate, with a mean annual temperature of 26 °C and a mean annual precipitation of 1244.7 mm; the soil type is a leptosol, and the arboreal vegetation is dominated by *Brosimum alicastrum* Sw., *Bursera simaruba* L., *Manilkara zapota* (L.) P. Royen, and *Cocos nucifera* L. (Carrillo et al. 2009). Fragments of each glomerocarp were stored in Eppendorf tubes with silica gel to preserve the spores (Crossay et al. 2026).

### Molecular analysis

For each morphotype, a fragment of glomerocarp was removed with a razor blade and used for total DNA extraction with the DNeasy PowerSoil Pro kit (Qiagen, Hilden, Germany), as described in Magurno et al. (2024). Partial SSU-ITS-LSU rDNA sequences (hereafter 45S) were obtained by PCR using the two primer sets SSUmAf–LSUmAr and SSUmCf–LSUmBr (Krüger et al. 2009).

Partial RPB1 sequences were obtained using the primers RPB1–3F1 and RPB1–5R (Błaszkowski et al. 2021a). All PCR reactions were performed with the Phusion Plus DNA Polymerase (Thermo Fisher Scientific, Waltham, MA, USA) according to the producer’s instructions. Downstream processing of amplicons (purification, cloning, screening, and plasmid extraction) were as in Crossay et al. (2026). Sequencing was performed at Genomed S.A. (Warsaw, Poland). Sequences were deposited in GenBank with accession numbers: 45S = QB356234-QB356246; RPB1 = QB358495-QB358496.

### Phylogenetic analyses

Following preliminary BLASTn queries, four distinct datasets were assembled for two purposes: to determine the phylogenetic position of the two specimens among members of *Glomerales* and to review the status of *Silvaspora multisubtendens* and the family *Sclerocystaceae sensu* Oehl et al. (2026).

DsM (= dataset morph) consisted of a set of 155 rDNA sequences (partial 45S when available) representing the two specimens, 85 species of *Glomerales,* and 12 species of *Entrophosporales* as the outgroup. Within the ingroup, monospecific genera were represented by three sequences, otherwise one sequence per species was used. One sequence per species was also used in the outgroup.

DsC (= dataset concatenated) was assembled from DsM retaining species for which RPB1 sequences were available. *Nanoglomus plukenetiae*, *Delicatospora indica*, *Macrodominikia compressa*, *Melanoglomus titan*, *Parvocarpum badium*, *Funneliglomus sanmartinensis*, and *Microviscospora peruviscosa* were retained despite the lack of RPB1 sequences, as they were the only representatives of their respective genera. Overall, DsC consisted of a set of 128 rDNA sequences concatenated, except for the taxa listed above, with partial RPB1 sequences (partial exon4 - intron - partial exon 5), representing the two specimens, 62 species of *Glomerales* and 10 species of *Entrophosporales*.

DsS (= dataset SSU): to assess the phylogenetic position of *Sclerocystis coremioides*, solely in possession of the SSU sequence, *Sclerocystis* and *Parvocarpum* sequences were retrieved from EUKARYOME v.2.1 (Tedersoo et al. 2024b) when spanning the NS31 (Simon et al. 1992) and LSUmBr primer sites. Sequences of *Sclerocystis sinuosa* (SSU concatenated with 45S, all sequences from the isolate MD126), *Sclerocystis coremioides* (only SSU), specimen SS (45S) were included to assess the placement of the species. NS31-LSUmBr sequences of *Rhizoglomus* sp. from Stefani et al. (2025) were added as the outgroup. Overall, DsS consisted of a set of 41 rDNA sequences. DsE (= dataset environmental) was assembled from DsM by incorporating 12 genus-level lineages (gen18–gen30, with gen21 already represented by *Durabilispora carpatica*) proposed by Tedersoo et al. (2024a) within the *Sclerocystaceae*–*Rhizoglomeraceae* clade *sensu* Oehl et al. (2026), each represented by five sequences. Overall, DsE consisted of a set of 215 rDNA sequences (partial 45S when available).

Datasets alignment was performed with MAFFT v.7 (Katoh and Standley 2013) using the E-INS-i iterative refinement algorithm. For DsC, concatenation of rDNA-RPB1 sequences followed the procedure described in Magurno et al. (2024). Alignments were edited in MEGA v5 (Tamura et al. 2011), cropping overhanging ends at the primer sites. Both DsM and DsC datasets were used for maximum likelihood (ML) and Bayesian inference (BI), following the partitioning strategy and substitution models described by Esmaeilzadeh-Salestani et al. (2025), with 3 additional partitions (two exons and the intron between them) for DsC. Maximum-likelihood (ML) analyses were conducted with RAxML-NG (Kozlov et al. 2019) with branch support estimated using 1,000 bootstraps. Bayesian phylogenetic inference (BI) was performed in MrBayes v.3.2.6 (Ronquist et al. 2012), with two independent Markov chain Monte Carlo runs, four chains, 10 million generations, a stop rule of standard deviation of split frequencies = 0.009, and sampling every 1,000 generations. Clades were considered supported when ML bootstrap values were ≥ 70% and BI posterior probabilities ≥ 0.95. The ML analyses of the largest dataset, DsE, were conducted with IQ-TREE v.2.2.5 (Minh et al. 2020) using 1,000 ultrafast bootstrap (UFBoot) and 1,000 SH-aLRT replicates as parameters for estimation of branch support. Clades were considered supported when SH-aLRT values were ≥80% and UFBoot values were ≥95%, according to the recommendations of Guindon et al. (2010) and Minh et al. (2013).

### Microscopy and nomenclature

Macroscopic description of glomerocarps follows that proposed by Crossay et al. (2026). Phenotypic, histochemical, and morphological characteristics of the spores were determined based on 50–100 spores mounted in water, PLVG, and PVLG+Melzer 1:1 (Błaszkowski 2012). The types of layers and walls were described according to Błaszkowski (2012) and Walker (1983). The color of glomerocarp, peridium, glebal hyphae, spores, and layers was determined according to Kornerup and Wanscher (1983). We adopted the term glomerocarps (=sporocarps) proposed by Jobim et al. (2019). Fungal nomenclature and the authors of the names were referenced in MycoBank (https://www.mycobank.org/). Reference specimens of the proposed new species were deposited as holotypes in the fungal collection of Herbario Xal del Instituto Nacional de Ecología (INECOL) and isotypes deposited in the Colección de hongos micorrízicos, de la Facultad de Ciencias Agrícolas-Universidad Veracruzana (CHM-FCA), and the Herbario micológico “José Castillo Tovar” del Instituto Tecnológico de Ciudad Victoria (ITCV).

## Results

### General data and phylogeny

Sequences of the 45S rDNA and RPB1 molecular markers were successfully obtained from representative sporocarps of the two morphotypes, designated Gm and SS. BLASTn analysis using 45S sequences indicated that the two morphotypes represented two potential new species in the *Glomerales*. Excluding environmental samples, the closest neighbour of Gm was *Complexispora mediterranea* (OQ437306, ca. 92.6% identity), whereas that of SS was *Sclerocystis sinuosa* (PQ459440.1, ca. 89.8% identity). Sequences obtained from both Gm and SS exhibited approximately 6% intraspecimen variability. Similarly, considering the RPB1 sequences, the closest neighbour of Gm was *Complexispora mediterranea* (OQ435056, ca. 97.3% identity), whereas that of SS was *Sclerocystis sinuosa* (HG315990, ca. 93% identity). The phylogenies inferred from the DsM dataset (Fig. 1) confirmed the novelty of the species suggested by the BLASTn results. ML and BI analyses recovered congruent tree topologies in which sequences of the two species grouped in two distinct, fully supported clades (ML=100, BI=1.00). The sister relationship of the Gm clade to *C. mediterranea* and *C. multistratosa* supported its placement in the genus *Complexispora*, and the new species is hereafter referred to as *C. ferrerae*. Conversely, within the *Sclerocystaceae*, the SS clade did not form any supported sister relationship with the other generic clades. Considering the DsS analysis presented below, the SS species will hereafter be referred to as *Sclerocystis tamaulipensis*, whereas the former *Sclerocystis* lineage represented by *S. sinuosa* will be treated as *Malacocystis*, with the species referred to as *M. sinuosa*. At family level, branch support values strongly indicate that *Sclerocystaceae* and *Rhizoglomeraceae sensu* Oehl et al. (2026) and Błaszkowski et al. (2026) are not supported. Considered together, *Sclerocystaceae* and *Rhizoglomeraceae* formed a highly supported clade (ML=98, BI=1.00), whereas among their genera, only *Malacocystis* and *Parvocarpum* formed a sister relationship with partial support (ML=55, BI=0.99).

**Figure 1.**
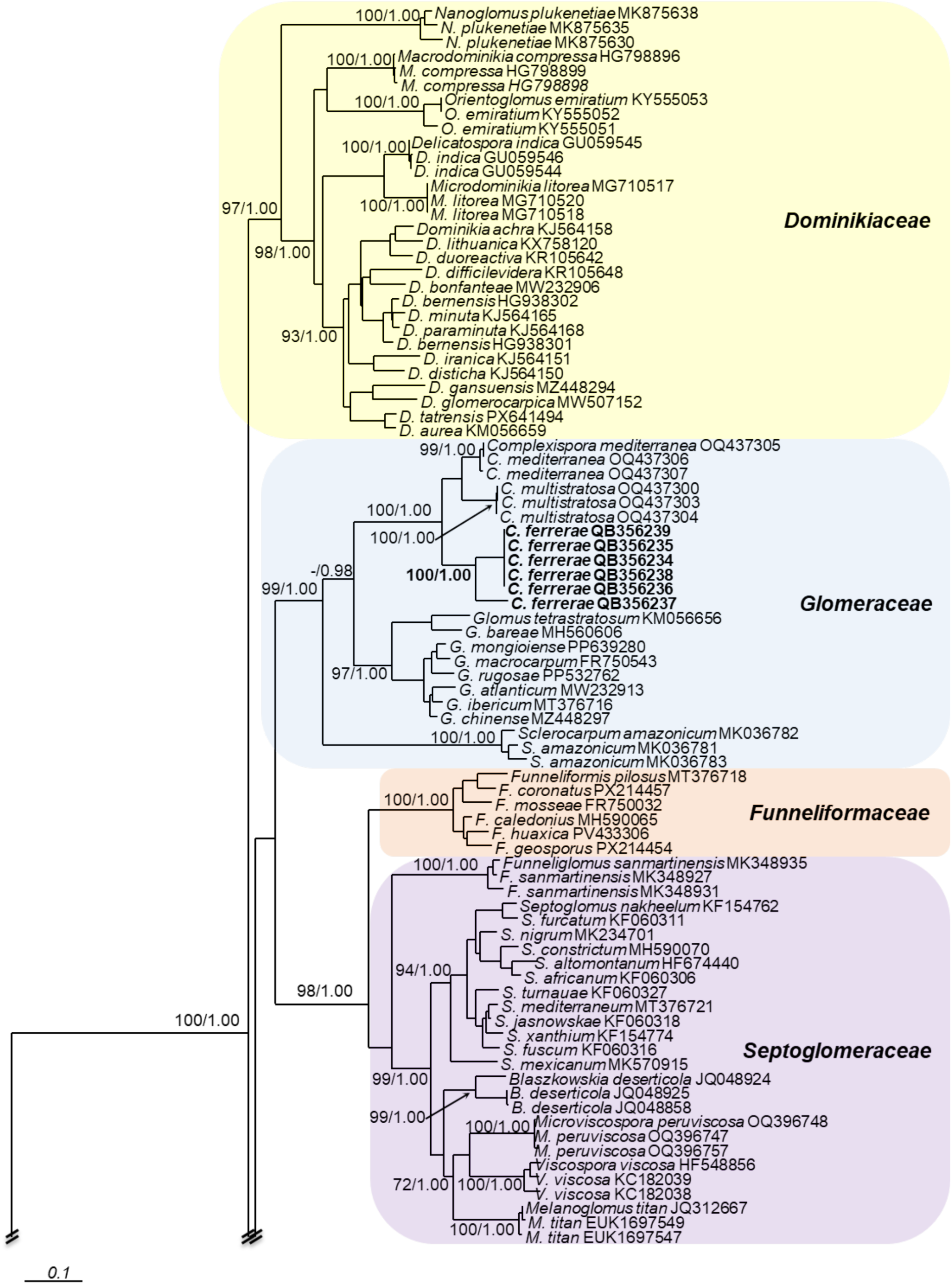
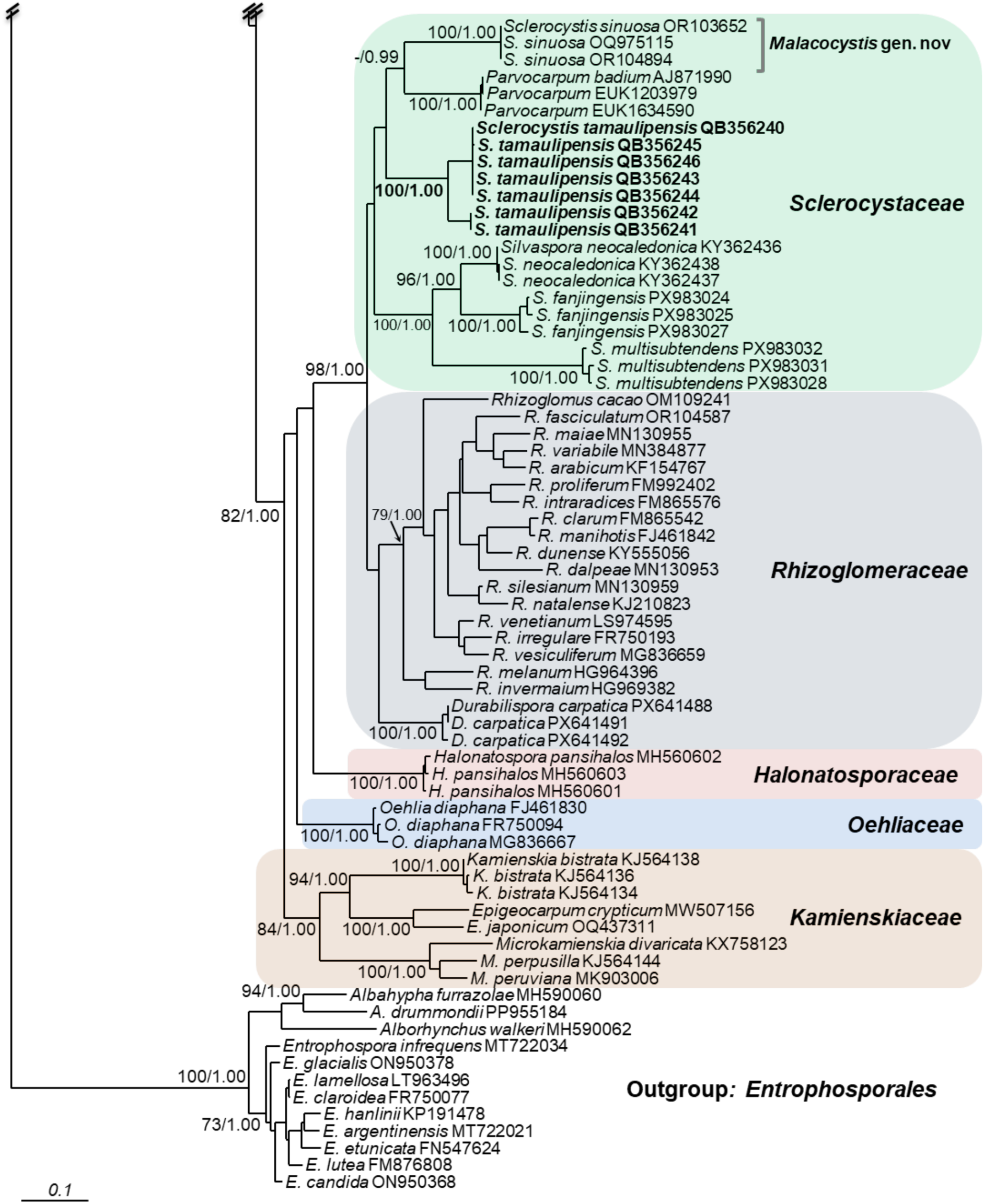
Phylogenetic consensus tree depicting the topology obtained from maximum-likelihood and Bayesian inference analyses of a 45S dataset including sequences of *Sclerocystis tamaulipensis* sp. nov and *Complexispora ferrerae* sp. nov. (indicated in bold), together with representative members of the *Glomerales*. For monospecific genera, three sequences of the species were included; otherwise one sequence per species was used. Three sequences for species were also included for *Silvaspora*, which was examined for a possible further generic split. Colored boxes delimit the recognized families within the *Glomerales*. Sequences of the *Entrophosporales* were used as the outgroup. For the Bayesian inference, all convergence diagnostics indicated that convergence had been achieved (ASDSF < 0.009; average PSRF for parameter values = 1.002). Values on the branches represent maximum-likelihood bootstrap support (BS) and Bayesian posterior probabilities (PP); only BS ≥ 70% and PP ≥ 0.97 are shown. With the exception of *Silvaspora*, BS and PP values within generic clades are not shown. The scale bar indicated 0.1 substitutions per site.

The phylogenies inferred from the DsC dataset (Suppl. material 2) confirmed the novelty and phylogenetic placements of *C. ferrerae* and *S. tamaulipensis*. *Sclerocystis*, *Parvocarpum*, *Silvaspora* and *Malacocystis* formed a supported clade (ML=86, BI=1.00), whereas a clade with *Durabilispora* and *Silvaspora* received only partial support (ML=86, BI=0.93). As in the DsM phylogenies, the *Sclerocystaceae*-*Rhizoglomeraceae* clade received high support (ML=91, BI=1.00).

The phylogenies inferred from the DsS dataset (Suppl. material 3) showed that *S. coremioides* and *S. tamaulipensis* are congeneric, whereas *S. sinuosa* represents a distinct generic lineage. As *S. coremioides* is the type species of *Sclerocystis*, the genus name must remain associated with the clade containing this species. Accordingly, *S. sinuosa* is transferred to a newly erected genus, *Malacocystis* , for which it is designated as the type species. Both generic lineages were fully supported and recovered as sister clades (ML=92, BI=1.00). The reasons for retaining *S. coremioides* and *S. tamaulipensis* as distinct species are presented in the Discussion.

The phylogenies inferred from the DsE dataset, including environmental lineages at genus level suggested by Tedersoo et al. (2024a), depicted a more complex situation regarding the status of *Sclerocystaceae* and *Rhizoglomeraceae* (Fig. 2). All six genera and 12 environmental genus-level lineages were included in a fully supported clade sister to the families *Kamienskiaceae*, *Oehliaceae* and *Halonatosporaceae*. Within this clade, only *Silvaspora* formed a supported group (UFBoot = 99, SH-aLRT = 99) with 10 environmental lineages (gen20 and gen22– gen30), whereas the remaining lineages did not form any supported sister relationships. Additionally, sequences representing *Silvaspora multisubtendens* were placed in a fully supported clade within the lineage gen25, therefore indicating that the species represents a new genus, hereafter referred to as *Tedersoonia*. Comparisons among sequences within this clade showed an intrageneric dissimilarity of ca. 10%.

**Figure 2.**
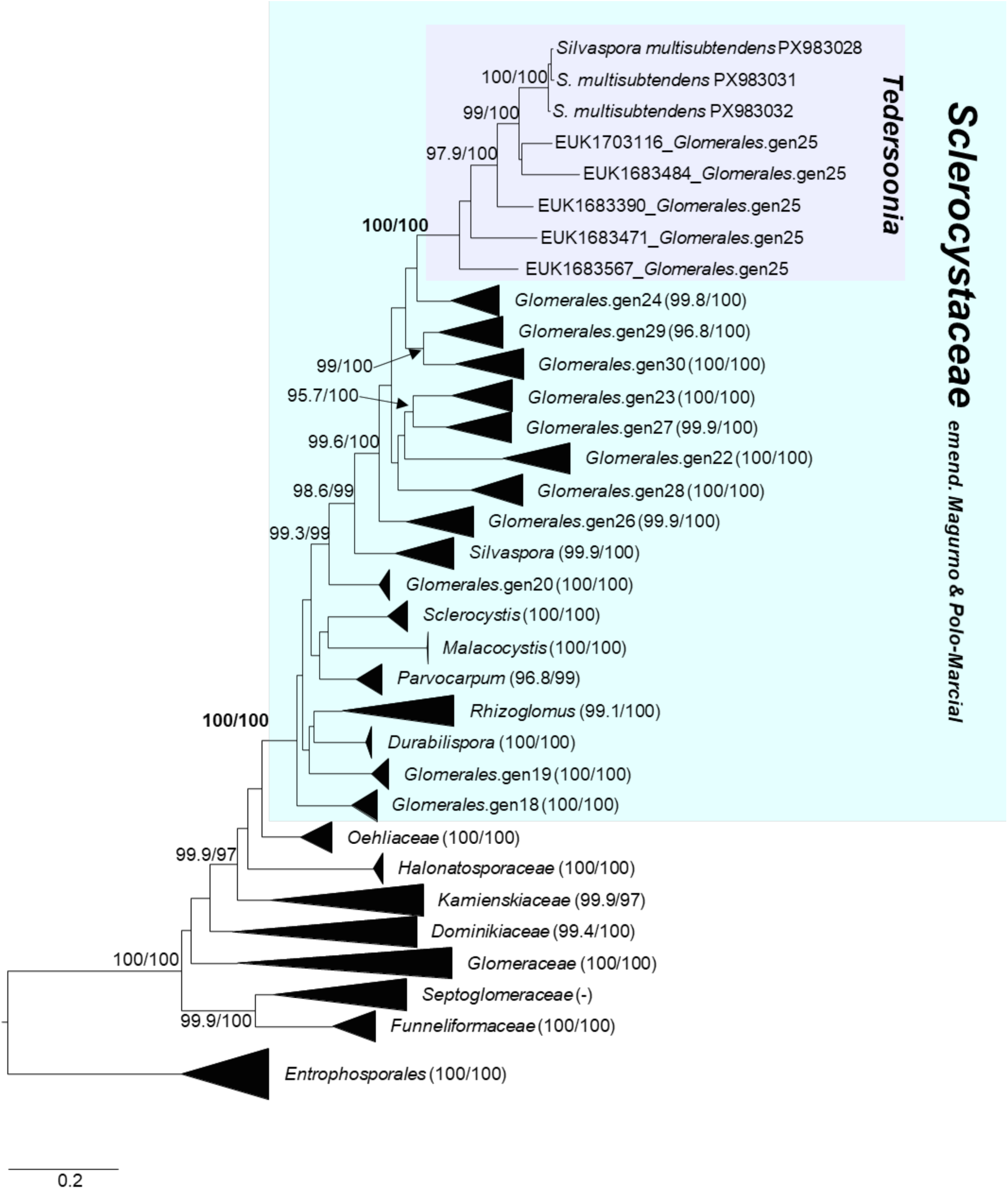
Phylogram generated from Maximum Likelihood analysis conducted in IQ-TREE2 based on the 45S-DsE dataset, including representative members of the *Glomerales*, 12 genus-level lineages proposed by Tedersoo et al. (2024a) within the *Sclerocystaceae*– *Rhizoglomeraceae* clade *sensu* Oehl et al. (2026), and members of the *Entropsosporales* as the outgroup. Generic clades are collapsed to facilitate visualization, and their support values (SH-aLRT/UFBoot) are shown aside, while those for deeper relationships are indicated on the branches when SH-aLRT ≥80% and UFBoot ≥95%. The light blue box represents the fully supported *Sclerocystaceae* emend., Magurno & Polo-Marcial (see Taxonomy for details). Furthermore, the phylogram shows the placement of *Silvaspora multisubtendens* sequences within the environmental generic clade *Glomerales*_gen25, now recognized as *Tedersoonia* gen. nov. (lilac box). The scale bar indicated 0.2 substitutions per site. Alignments and tree files are provided as Suppl. material 4. Accession numbers with references for the sequences employed in the phylogenetic analysis are provided as Suppl. material 5.

Taken together, these results justify an emendation of *Sclerocystaceae* to encompass the strongly supported clade comprising *Sclerocystis*, *Rhizoglomus*, *Durabilispora*, *Malacocystis*, *Parvocarpum*, *Silvaspora* and *Tedersoonia*, as detailed in the Taxonomy section.

### Taxonomy

***Sclerocystaceae* Oehl, G.A. Silva, & Sieverd. emend. Magurno & Polo-Marcial**

#### Type genus

*Sclerocystis* Berk. & Broome

#### Other genera

*Durabilispora* Błaszk. et al., *Malacocystis* Magurno & Polo-Marcial, *Parvocarpum* Magurno, *Rhizoglomus* Sieverd. et al., *Silvaspora* Błaszk. et al., and *Tedersoonia* Magurno & Polo-Marcial.

#### Genus description

Spores formed in loose aggregates, in groups, or singly, either in the soil or within roots. When formed in compact sporocarps, the spores may be arranged irregularly along a subtending hypha of varying length or around a central plexus and may be enclosed by a peridium or lack one entirely. In glomerocarpic formations, spores are arranged radially within compact sporocarps that form among glebal hyphae. Spore wall generally consists of 2 to 4 (up to five) distinct layers, one or more of which may separate from the others under pressure. Subtending hyphae are cylindrical, rarely funnel-shaped and are the same color as the spore wall or a lighter shade. Pore, either open or closed by a septum, located at the base of the spore or slightly below it. Form structures typical of arbuscular mycorrhizae that stain dark blue with trypan blue.

***Sclerocystis* Berk. & Broome emend. Magurno & Polo-Marcial**

#### Genus description

Spores form around a central plexus in compact sporocarps covered by dense Melzer’s reactive peridium (pale violet (14D6) to dark violet (13F8)), solitary in the soil or gregarious in organic matter forming long chains joined by peridium hyphae (up to 9 sporocarps). Sporocarps can be enclosed within larger glomerocarps, between the gleba and paraphysis-like hyphae. Spore wall consists of 1 to 3 thin layers of constant thickness throughout the wall, none of which are stained with Melzer’s reagent. Subtending hypha cylindrical, slightly bell-shaped, formed by 1-2 layers, pore open or closed by a straight or slightly curved septum at the base of the spore or often below.

#### Type genus

*Sclerocystis coremioides* Berk. & Broome , J. Linn. Soc., Bot. 14(no. 74): 137. 1873. [1875].

### Description of new species

***Sclerocystis tamaulipensis* Polo-Marcial, Szczecińska, J. García, de la Fuente & Magurno sp. nov.**

#### MycoBank No

it will be provided after the review.

**Fig 1, 3A–H; Suppl. materials 2, 3**

#### Typification

Gómez Farías, La Alamillosa, Reserva de la Biosfera “El Cielo”, found on the roots and rhizosphere of *Liquidambar styraciflua* L. in tropical mountain cloud forest, at 540 m asl (23°1’ 26.2”N, 99° 9’ 57.5”W,) 21 september 2024, Sánchez-Flores M (***holotype*:** XALH-XXX will be added after the review; ***isotype:*** CHM-FCA slide no. 013; **isotype:** ITCV-3535). Genbank: partial 45S = QB356240-QB356246; partial RPB1 = QB358496. All the attempts to establish single-species pot cultures failed.

#### Etymology

*Latin, tamaulipensis,* refers to the state of Tamaulipas, Mexico where the species was first found.

#### Diagnosis

Differs from other species of *Sclerocystistaceae* by a combination of two levels of complexity: i) spores organized around a central plexus, forming compact sporocarps enclosed by a peridium; these, in turn, ii) are situated within the gleba, from which long, “paraphysis-like” hyphae emerge, constituting a glomerocarp; and iii) the nucleotide composition of 45S and RPB1 sequences.

#### Description

Hypogeous glomerocarps, gregarious, compact and pulvinate to irregular in shape, spongy in texture, white (1A1) when fresh, light yellow (3A3) to pale yellow (3A8) when dry, 4–9 × 1.5–3 mm (Fig. 3A). Paraphysis-like hyphae are arranged vertically; bright yellow (1A2) to golden yellow (2A3). They reach a length of 200–900 µm and consist of two layers of the same color, with thicknesses of 1–2 µm and 2–3 µm, respectively (Fig. 3A, C, D). These hyphae emerge from a compact gleba, 100–140 µm thick, composed of interwoven hyphae that range from subhyaline to bright yellow (1A2), along with an additional layer 0.8– 1 µm thick. Within the gleba, there are 20 to 50 compact, subglobose (290–320 × 300–310 µm) or, more frequently, ovoid (300–490 × 220–450 µm) sporocarps; light brown (5B4) to dark brown (5F8) and are enclosed by a dense layer of interwoven hyphae ( peridium) 20–40 µm thick; hyphae 5–9 µm wide with walls 1.5–2.5 µm thick, staining pale violet (14D6) to dark violet (13F8) (Fig. 3 B, E, F). Spores are formed radially from a central plexus (180–230 × 150–200 µm in diam.), generally clavate (45–55 × 85–115 µm), occasionally obovate to elliptical (55–60 × 80–87 µm), bright yellow (2A5) to pastel yellow (3A3). Spore wall consists of three layers (swl1–3): the first (swl1) is subhyaline, semi-persistent, semi-flexible, frequently absent in mature spores, and 0.5–0.8 µm thick (Fig. 3G, H); the second layer (swl2) is pastel yellow (3A3), laminated, smooth, and 2–3.2 µm thick; and the third layer (swl3) is hyaline, flexible, permanent, and strongly adherent to swl2, 0.5–1 µm thick (Fig. 3G, H). None of the layers stains with Melzer’s reagent. Subtending hypha cylindrical to slightly flared, fragile, commonly detached, and often difficult to observe due to its proximity to hyphae of central plexus 9–11 µm wide at the spore base (Fig. 3G, H). Wall subtending hyphae (shwl) consists of two layers continuous with the spore wall; layer 1 is 0.5 µm thick (generally absent), while the second layer is 2–5 µm thick near the spore base, thinning distally to 1–1.5 µm. The pore is 5–7 µm in diameter, occluded by a thickening of SWL2 or by a straight or frequently invaginated septum 2–3 µm thick, positioned below the spore base (Fig. 3G). Germination is unknown.

**Figure 3.**
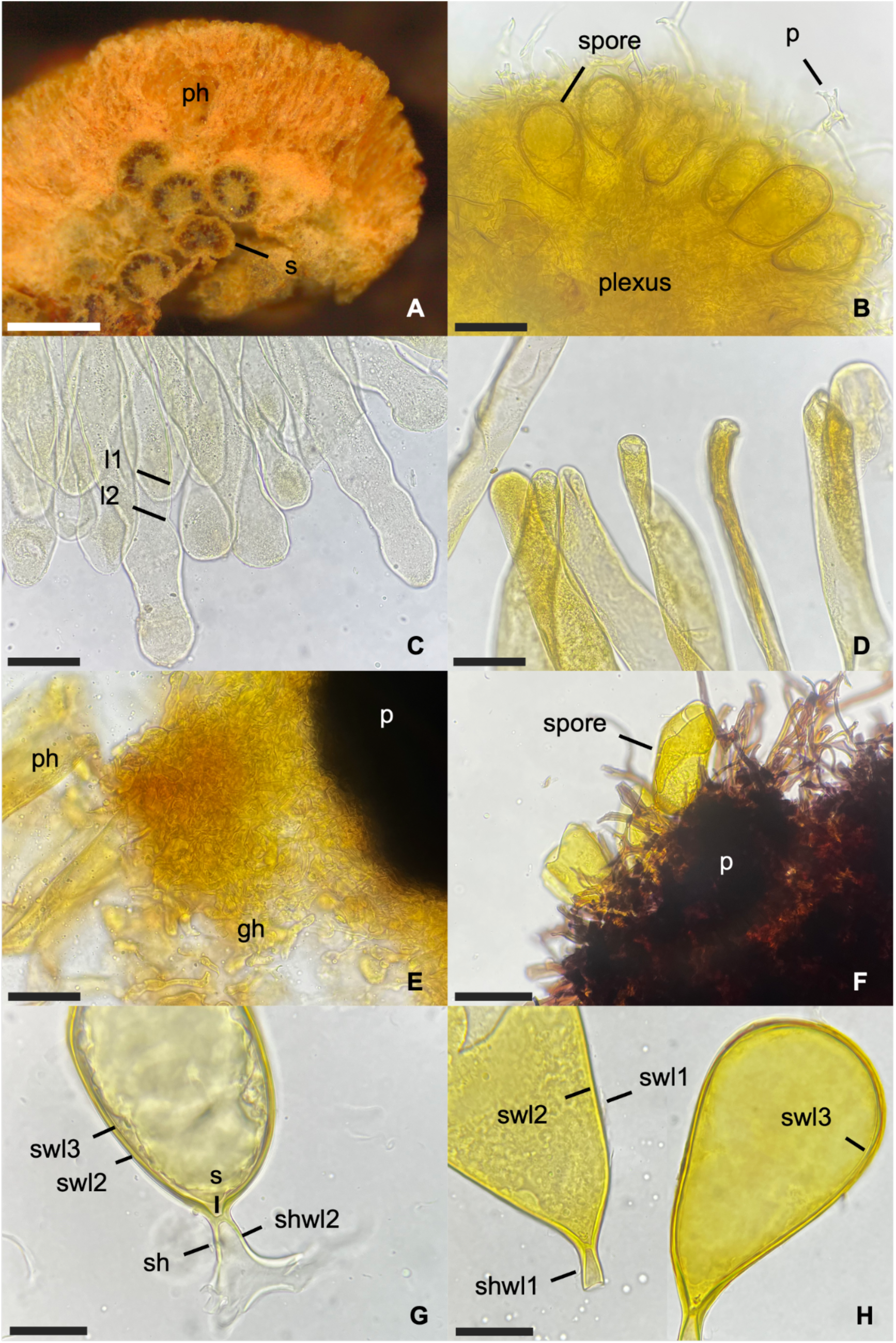
Sclerocystis tamaulipensis. **A.** Glomerocarp with paraphysis-like hyphae (ph) and radial sporocarps (s); **B.** Spores formed radially from a central plexus and covered by a peridium (p); **C-D.** Paraphysis hyphae with two layers (L1 and L2); aggregates covered by (stained) peridium, with unstained glebal hyphae (gh) from which long paraphysis hyphae (ph) emerge; **F.** Spores covered by peridium; **G-H.** Spore wall with three layers (swl1–3), a subtending hypha with a thin septum (s); **C, G and H.** Spores in PVLG; **D, E and F.** Spores in PVLG+Melzer v/v 1:1. Scale bar: (**A**); 500 μm (**B-E**); 50 μm (**F-H**); 20 μm.

#### Mycorrhizal associations

Attempts to grow the species in trap and monosporic cultures failed.

#### Ecology and distribution

According to BLASTn searches based on a 97% sequence identity threshold, *Sclerocystis tamaulipensis* has a distribution restricted to the tropical broadleaf forest biomes of Brazil (EUK1694848, EUK1694831) and Puerto Rico (EUK1104322), and one occurrence associated to marine saltwater environment in Kenya (EUK1268904).

***Complexispora* Błaszk., B.T. Goto, Niezgoda & Magurno emend. Polo-Marcial, Szczecińska & Magurno**

#### Type genus

*Complexispora multistratosa* Błaszk., B.T. Goto, Niezgoda & Magurno 2023

#### Other accepted species

*Complexispora mediterranea* Błaszk., B.T. Goto, Niezgoda & Magurno, Mycol. Progr. 22: 7 (2023).

#### Genus description

Produces glomoid spores singly, in compact or loose clusters, or within large epigeous or subhypogeous glomerocarps consisting of peridium and gleba. Spores are light yellow to brown, generally globose to subglobose (62‒230 μm in diam.) or ovoid (40‒ 180 × 54‒210 μm). Spore wall composed of four to six layers; the first and second layers often expand in PVLG preparations, forming a halo, while two of the layers consist of very thin sublayers (laminae); only the first layer stains with Melzer’s reagent. Subtending hyphae are one or two, cylindrical or funnel-shaped, with a color continuous or discontinuous with the spore wall; occasionally, a hypha may divide into two thinner ones. Hyphae composed of two to four layers continuous with the spore wall, with the exception of the innermost layer. Subtending hypha pore open or closed by a septum formed by the innermost layer, connected to the inner surface of the thicker layer. Forms mycorrhizal structures such as arbuscules, intraradical and extraradical hyphae, and vesicles that stain dark in 0.1% trypan blue.

### Description of new species

*Complexispora ferrerae* Polo-Marcial, de la Fuente, Szczecińska & Magurno sp. nov.

**MycoBank No.** it will be provided after the review.

Figs 1, 4A–H; Suppl. materials 2

**Figure 4.**
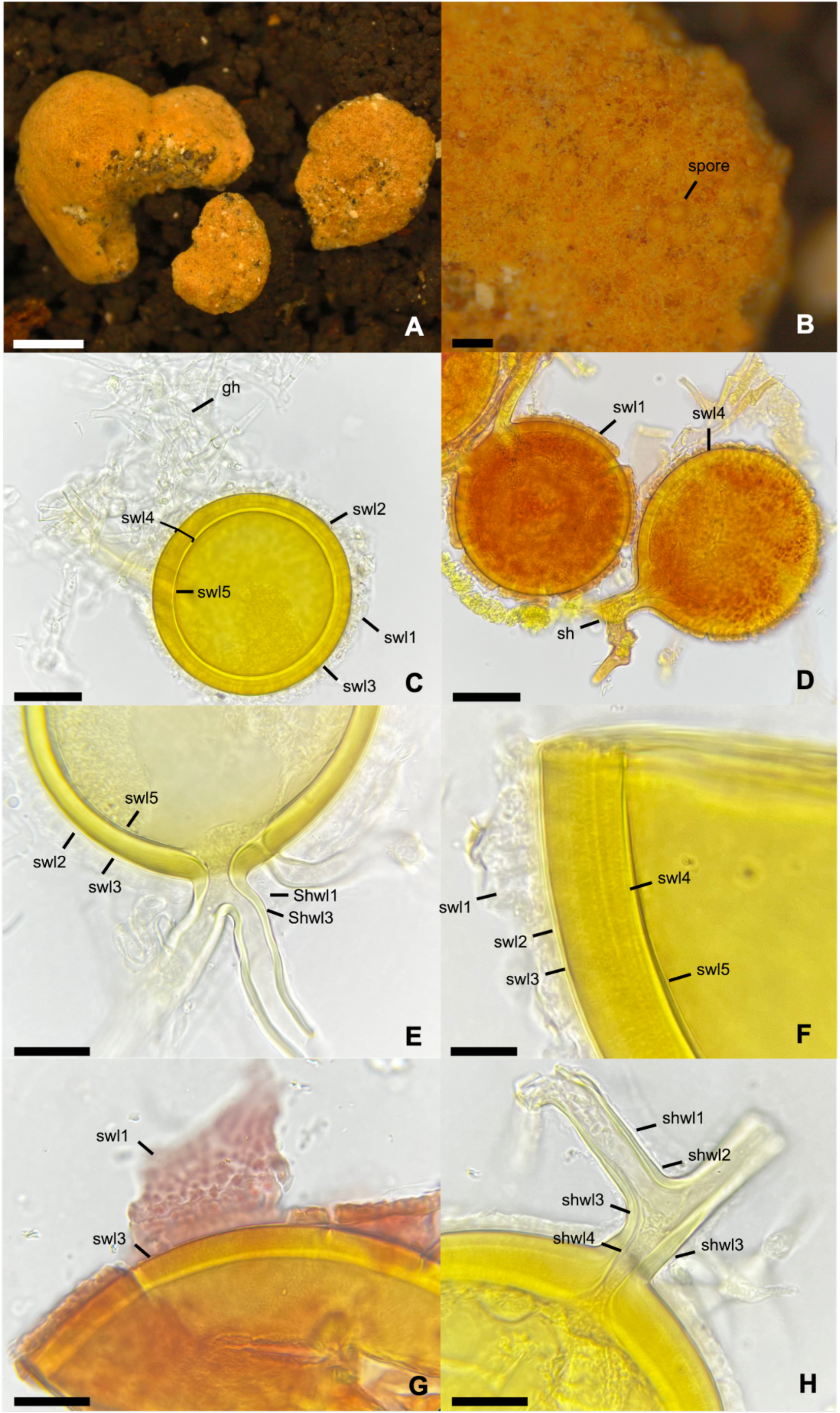
Complexispora ferrerae. **A.** Intact glomerocarps; **B.** spores emerging from the peridium; **C-D.** Intact spores, glebal hyphae (gh), spore wall (swl1-5), and subtending hyphae (sh); **E, H.** Wall of the subtending hyphae (shwl1-3), spore wall (swl2, 3 and 5); **F, G.** Spore wall with five layers, swl1 stained in Melzer’s reagent. **C, E, F and H.** Spores in PVLG; D and G. Spores in PVLG+Melzer v/v 1:1. Scale bar: (**A**); 2 mm (**B**); 500 μm (**C, D**); 100 μm (**E, G, H**); 20 μm (**F**); 10 μm.

#### Typification

Calderitas, Othón P. Blanco, Chetumal, Quintana Roo, Mexico. Sporocarps isolated from tropical semi-evergreen forest, at 11 m asl (18°34’23.90“N, 88°14’50.26“W), October, 2023, Javier de la Fuente (***Holotype:*** XALH-XXX will be added after the review; ***isotype:*** CHM-FCA slide no. 010). Genbank: partial 45S = QB356234-QB356239; partial RPB1 = QB358495. All the attempts to establish single-species pot cultures failed.

#### Etymology

Latin *ferrerae*, in honor of Dr. Ronald Ferrera-Cerrato, Colegio de Postgraduados, in recognition of his contribution to the study of arbuscular mycorrhizal fungi in Mexico.

#### Diagnosis

differs from other *Complexispora* spp. by i) formation of spores in large glomerocarps (4–9 × 1.5–3 mm), ii) a five-layered wall and its phenotypic and histochemical properties, iii) one or two subtending hyphae that often branch into two hyphae within 10 µm of the spore base, and iv) the nucleotide composition of 45S rDNA and RPB1 sequences.

#### Description

Glomerospores formed in gregarious, subhypogeous, compact, pulvinate to irregular glomerocarps with differentiated peridium and gleba. Glomerocarps with a cottony texture, light yellow (3A3) to pale yellow (3A8), 4–9 × 1.5–3 mm (Fig. 4A, B). Peridium covers the spores totally or partially, with interwoven hyphae light yellow (1A3) to golden yellow (2A6), 5–10 μm wide and a wall 0.5–1.5 μm thick (Fig. 4B). Gleba formed by subhyaline hyphae (1A2) to light yellow (1A3), 6–15 μm wide and a wall 1–2 μm thick. Glomerocarps contain hundreds of randomly arranged, blastically formed spores at the tip of a subtending hypha, bright yellow (1A7) to golden yellow (2A8), globose to subglobose, (130–) 150 (−190) μm diam., with two-layered globose abortive spores 50–85 μm diam. (Fig. 4A–D) The wall is composed of five layers, layer 1; forming the spore surface, evanescent, uniform, with visible laminations (<0.5 μm thick) near the second layer, observable only in spores subjected to little pressure (Fig. 4C, D), hyaline to subhyaline, 5–12 μm when intact, occasionally partially or completely degraded in older spores. Layer 2, permanent, uniform, semi-flexible, smooth, subhyaline to bright yellow (1A3), 1‒1.5 μm thick. Layer 3, permanent, flexible, smooth, bright yellow (1A3) to light yellow (2A5), 1.2‒2 μm thick and strongly bonded to layer 2. Layer 4, laminated, permanent, light yellow (2A5) to golden yellow (2A7), (7‒) 12 (‒17) μm thick, composed of very thin sheets, < 0.5 μm thick (Fig. 4C–F). Layer 5 permanent, uniform, flexible or semi-flexible, concolorous, and strongly adhered to layer 4, 1‒1.5 μm thick, only observable when applying strong pressure to the spores (Fig. 4E, F). In Melzer’s reagent, hyphae glebal and layer 1 are stained reddish (9B8) (Fig. 4D, G). One subtending hypha or occasionally two, frequently the hypha bifurcates into two hyphae, discontinuous in color with the spore wall, light yellow (2A3) to golden yellow (2A6), straight or recurved, slightly funnel-shaped, rarely cylindrical, 15–23 μm wide at the base of the spore (Fig. 4E, H). The wall of subtending hypha is composed of 4 layers, with a total thickness of (4–)7(–9) μm at the spore base. Layers 1 and 2 are usually deteriorated or absent in older spores. The pore is 3–7 μm wide, when occluded, this is due to the thickening of the fourth septum and a slightly curved septum formed by SWL5 at or slightly below the base; typically, the subtending hypha lacks a septum. Subhyaline oily substance spore content. Germination unknown.

#### Mycorrhizal associations

Attempts to grow the species in trap and monosporic cultures failed.

#### Ecology and distribution

According to BLASTn searches based on a 97% sequence identity threshold, *C. ferrerae* has a potential occurrence only in the tropical broadleaf forest biome from Campeche, Mexico (EUK1676730).

### Erection of new genera and new combinations

***Tedersoonia* Magurno & Polo-Marcial**

**MycoBank No.** it will be provided after the review.

#### Etymology

*Tedersoonia,* in honour of Professor Leho Tedersoo, University of Tartu, Estonia, in recognition of his major contributions to fungal taxonomy, phylogeny and ecology.

#### Type species

*Tedersoonia multisubtendens* (X. Zhong & L. Jiang) Magurno, Szczecińska, Guido W.W. & Polo-Marcial comb. nov. **MycoBank No**: Added after the review.

#### Diagnosis

Differs from other genera within the *Glomerales* by forming spores with two or more subtending hyphae that differ in color from the spore wall, as well as by the nucleotide composition of 45S rDNA and RPB1 sequences.

#### Genus description

As that in Zhong et al. (2026).

*Malacocystis* gen. nov. Magurno & Polo-Marcial MycoBank No. it will be provided after the review.

#### Etymology

from the Greek *malakós* (= soft) and *kýstis* (= bladder) in reference to the soft, bladder-like aggregates formed by the type species.

#### Type species

*Malacocystis sinuosa* (Gerd. & B.K. Bakshi) Magurno & Polo-Marcial

#### Basionym

*Sclerocystis sinuosa* Gerd. & B.K. Bakshi, Trans. Brit. Mycol. Soc. 66 (2): 343 (1976).

#### Synonym

*Glomus sinuosum* (Gerd. & B.K. Bakshi) R.T. Almeida & N.C. Schenck, Mycologia 82 (6): 710 (1990).

#### Diagnosis

Differs from other genera within the *Glomerales* by the formation of predominantly clavate and ovoid spores arranged radially in compact, easily broken-apart aggregates; ii) a spore wall that is notably thicker at the apex and base than along the sides; and iii) the nucleotide composition of the sequences in the SSU-ITS-LSU region of the rDNA.

#### Genus description

Spores formed in compact aggregates, covered by or lacking a peridium, developed from a “hyphal stalk“; occur singly in the soil, are rarely found in clusters, or within the roots. Spores originate radially from a central plexus and are typically clavate, obovoid, or elliptical in shape, the spore wall consists of 1 to 3 distinct layers; in some cases, the laminated layer is thicker at the base and the apex than along the sides. The subtending hypha is cylindrical or slightly flared, composed of 1 or 2 layers, and is occluded either by a thin septum or by a thickening of the primary wall layer. Form vesicular-arbuscular mycorrhizal structures that stain dark blue with trypan blue.

### Morphological observation of *Malacocystis*

Based on the morphological characteristics of *Malacocystis*, specifically the organization of spores into sporocarps, spore shape, spore wall structure, and subtending hyphae, three species currently classified within *Glomus* clearly exhibit the described morphology; consequently, *Glomus clavisporum*, *Glomus liquidambaris*, and *Glomus taiwanense* are transferred to *Malacocystis*.

*Malacocystis clavispora* (Trappe) Polo-Marcial & Magurno comb. nov. MycoBank No. it will be provided after the review.

#### Basionym

*Sclerocystis clavispora* Trappe, Mycotaxon 6 (2): 359 (1977).

*Malacocystis liquidambaris* (C.G. Wu & Z. C. Chen) Magurno & Polo-Marcial comb. nov. MycoBank No. it will be provided after the review.

#### Basionym

*Sclerocystis liquidambaris* C.G. Wu & Z.C. Chen, Trans. Mycol. Soc. Rep. China 2 (2): 74 (1987).

*Malacocystis taiwanensis* (C.G. Wu & Z.C. Chen) Polo-Marcial & Magurno comb. Nov

#### MycoBank No

it will be provided after the review.

#### Basionym

*Sclerocystis taiwanensis* C.G. Wu & Z.C. Chen, Trans. Mycol. Soc. Rep. China 2 (2): 78 (1987).

## Discussion

Phylogenetic analyses unequivocally revealed that the two glomerocarpic fungi found in northern and southeastern Mexico represent two new taxa in the *Glomerales*, described here as *Complexispora ferrerae* (family *Glomeraceae*) and *Sclerocystis tamaulipensis* in the family *Sclerocystaceae sensu* Magurno & Polo-Marcial. *Sclerocystis tamaulipensis* was recovered in a generic clade distinct from that of *S. sinuosa*, prompting an additional analysis that also included *S. coremioides*, the type species of *Sclerocystis*. This analysis confirmed that the two previously recognized species of *Sclerocystis* actually belong to different generic lineages, requiring the establishment of a new genus, *Malacocystis*, to accommodate *S. sinuosa*. *Sclerocystis tamaulipensis* is described as a distinct species from *S. coremioides* because the latter lacks the 45S barcode required for a reliable phylogenetic assessment at the species level. The SSU barcode can support the congeneric placement of the two species but often does not possess sufficient resolution for species delimitation. Furthermore, sequences of *S. tamaulipensis* resemble the situation reported in *Glomus* spp. (Magurno et al. 2024, Figure 4) regarding the potential detrimental effects of highly divergent paralogs on phylogeny. As in *Glomus* spp., sequences of *S.tamaulipensis* are in fact grouped in two clades showing ca. 6% sequence divergence, making a phylogeny based on mixed markers (SSU vs partial SSU-ITS-LSU) even less reliable. Therefore, we consider the morphological evidence clearly distinguishing the spores of *S. tamaulipensis* and *S. coremioides* sufficient to support their recognition as separate species.

Phylogenies inferred from DsM, DsC and DsE datasets, including sequences from representative species of *Glomerales* and eDNA sequences of genus-level lineages, prompted a reconsideration of the status of the families *Sclerocystaceae* and *Rhizoglomeraceae* as defined by Oehl et al. (2026). DsS is not representative of the *Glomerales*, as it was assembled solely to clarify the placement of *S. coremioides*, *S. tamaulipensis*, and the former *S. sinuosa*. Accordingly, the generic relationships recovered in the DsS phylogeny were not considered in the reorganization of families.

The recognition of *Sclerocystaceae* and *Rhizoglomeraceae* relied on both phylogenetic evidence and, to some extent, morphology (Oehl et al. 2026). Members of *Rhizoglomeraceae* produce spores singly, often within roots, in loose clusters, or in unorganized sporocarps, whereas members of *Sclerocystaceae* produce spores outside the roots, solitary or in loose clusters (*Silvaspora* and *Tedersoonia*), or in small compact sporocarps with spores arranged radially from a central plexus (Malacocystis, *Parvocarpum* and *Sclerocystis sensu* Schüßler & Walker 2010).

Our analyses, however, with the inclusion in the phylogenies of the recently described *Durabilispora* and *Sclerocystis* emend. Magurno & Polo-Marcial, revealed a less straightforward pattern. *Durabilispora*, described by Błaszkowski et al. (2026), was assigned to *Rhizoglomeraceae* based on a 45S–RPB1 phylogeny in which sequences of *Sclerocystis sensu* Schüßler & Walker and *Silvaspora* were used as outgroups. However, in the broader 45S phylogeny presented in the same article (Błaszkowski et al. 2026, Suppl. material 1), including representatives of all families of *Glomerales*, with *Entrophosporales* as outgroup, the clade formed by *Rhizoglomus* and *Durabilispora* received no support.

Our species-based 45S phylogeny supports the *Sclerocystaceae*–*Rhizoglomeraceae* clade within *Glomerales*, but shows no clear sister relationships inside it. Therefore, dividing this clade into two or multiple families is not justified unless individual genera are elevated to the family rank. The concatenated 45S–RPB1 phylogeny grouped *Sclerocystis*, *Parvocarpum* and *Malacocystis* in a supported clade that could potentially favor recognition as a separate family, also consistent with morphological evidence. However, we consider the lack of support for this clade in the 45S phylogeny sufficient reason to adopt a more cautious approach rather than proceed with its recognition as a family, together with two additional family-level lineages corresponding to the current *Durabilispora* and *Silvaspora* clades.

Further support for this cautionary decision comes from our phylogenetic analysis which included the genus-level environmental lineages detected by Tedersoo et al. (2024a). This analysis not only confirmed the lack of support for the *Sclerocystis*–*Parvocarpum*– *Malacocystis* clade, but also revealed at least two additional environmental genus-level lineages (*Glomerales*_gen18-19) that, under a classification retaining *Rhizoglomeraceae sensu* Oehl et al. (2026), would likewise require recognition at the family level. In light of this phylogenetic evidence, we therefore consider it more appropriate, at present, to treat *Rhizoglomeraceae* and *Sclerocystaceae* as a single family under the name *Sclerocystaceae*. This does not exclude the possibility that additional families may eventually be recognized within this clade, particularly if supported by both molecular and morphological evidence. Rather, it reflects a precautionary approach, since the currently available data would otherwise lead to fragmentation into several mostly monogeneric families, reducing the taxonomic usefulness of the family rank within *Glomeromycota*.

Our analyses strongly corroborate the genus-level lineages proposed by Tedersoo et al. (2024a), further demonstrating the predictive value of their eDNA-based phylogenetic framework. The lineage *Glomeraceae* gen25, now represented by the described species *Silvaspora multisubtendens*, can be formally recognized at the rank of genus as *Tedersoonia*. This represents the third genus predicted from eDNA-based phylogenies to be formally described following its original detection as an environmental lineage (Esmaeilzadeh-Salestani et al. 2025; Błaszkowski et al. 2026).

To date, *Sclerocystis tamaulipensis* is the only species within *Glomeromycota* that combines two levels of complexity regarding spore organization: compact, small, radially organized sporocarps (*Sclerocystis* type) enclosed within larger glomerocarps *sensu* Jobim et al. (2019). Rather than being covered by a dense peridium (composed of thin hyphae), glomerocarps are surrounded by long, wide, vertically arranged hyphae “paraphyses-like”, giving the glomerocarps a macroscopically a spongy texture.

Another species described with paraphysis-like hyphal structures is *Malacocystis liquidambaris* C.G. Wu & Z.C. Chen (Wu & Chen 1987), however, several morphological characters clearly distinguish it from the Mexican species. *Sclerocystis tamaulipensis* forms large glomerocarps containing several compact sporocarps. (Fig. 3A), whereas *M*. *liquidambaris* forms globose to subglobose radial aggregates reaching up to twice the size of those of *S*. *tamaulipensis* (Wu & Chen 1987; Hu 1988). Additionally, *S*. *tamaulipensis* spores are covered by interwoven hyphae forming a peridial mantle, from which long paraphysis-like hyphae emerge; in contrast, in *M*. *liquidambaris*, the paraphysis-like hyphae originate from the central plexus covering the spores (Figs. 1–4; Wu & Chen 1987; Hu 1988). Another clear difference lies in the paraphysis-like hyphae of both species: in *S*. *tamaulipensis* the hyphae are straight, thick and thin-walled, and have a rounded apex, whereas in *M*. *liquidambaris* the hyphae are notably narrow from the midpoint of the spore to the central plexus, and both the hyphae and their walls thicken at the distal end, taking on a bud-like shape (Fig. 1, 3 and 4 in Wu & Chen 1987). Finally, the wall of *S*. *tamaulipensis* consists of three layers of uniform thickness, whereas in *M*. *liquidambaris* only a single layer is described, the thickness of which increases at the spore apex (Fig. 5 in Wu & Chen 1987).

*Sclerocystis tamaulipensis* is notably distinguished from *S*. *coremioides* by: i) the formation of aggregates within the glomerocarps, and ii) phenotype and number of wall layers; in *S*. *tamaulipensis*, the wall consists of three layers, whereas in *S*. *coremioides* it is composed of a single thin layer (Almeida and Schenck 1990; INVAM, Goto et al. 2016). *Sclerocystis coremioides* typically forms solitary aggregates in the soil; however, it has also been documented to form large epigeous masses on organic matter in Brazil (Goto et al. 2016). In the latter case, it was observed to form brown-colored masses of sporocarps, composed of long, random chains of aggregates (up to nine), which clearly distinguishes them from the glomerocarps of *S*. *tamaulipensis* (Goto et al. 2016).

Phylogenetic analysis based on 45S sequences demonstrated that the closest relatives of *C. ferrerae* are *C*. *multistratosa* Błaszk., B.T. Goto, Niezgoda & Magurno and *C*. *mediterranea* Błaszk., B.T. Goto, Niezgoda & Magurno, with percentage identity of 92.6% and 91.8%, respectively. *Complexispora ferrerae* is distinguished from *C*. *multistratosa* and *C*. *mediterranea* primarily by the formation of large, compact, epigeous glomerocarps, in contrast to the spores, which are formed solitarily or in groups in *C*. *multistratosa* and *C*. *mediterranea*, respectively. In addition, *C. ferrerae* produces globose to subglobose spores ranging from bright yellow (2A8) to golden yellow (1A7); in *C*. *multistratosa* spores are commonly globose to subglobose and rarely ovoid ranging from pastel yellow (4B3) to brown (5E5), whereas *C*. *mediterranea* primarily forms ovoid spores ranging from pale yellow (4A3) to olive (3E8) (Błaszkowski et al. 2023). Globose to subglobose spores are smaller in diameter in *C*. *mediterranea* (62–93–12 μm diam.) compared to those *Co*. *multistratosa* (130–173–230 μm diam.) and *C. ferrerae* (130–150–190 μm diam.). Another clear difference lies in the number of wall layers: *C*. *ferrerae* has 5 layers, compared to the 6 and 4 wall layers found in *C*. *multistratosa* and *Co*. *mediterranea*, respectively (Błaszkowski et al. 2023). Interestingly, *C. ferrerae* often exhibits two subtending hyphae, just like *C*. *mediterranea*; however, the subtending hypha of *C. ferrerae* shows a color change (becoming lighter) starting from the hyphal base relative to the spore wall. Additionally, the wider hypha typically bifurcates at a diameter 10–15 μm, below the base of the spore; furthermore, the subtending hypha of *C*. *mediterranea* is on average narrower (13.7 μm) than those *C. ferrerae* (18 μm) and *C*. *multistratosa* (23.6 μm). The wall of hypha subtending the spore base is thicker in *C*. *multistratosa* (5.3–9.3–15 μm) compared to *C. ferrerae* (4–7–9 μm) and *C*. *mediterranea* (3.5– 6.0–9.6 μm). Consequently, the average pore diam. is smaller in *C*. *multistratosa* (2.6 μm) than in *C. ferrerae* (5 μm) and *C*. *mediterranea* (5.7 μm). Morphologically, *C. ferrerae* can be confused with *G*. *macrocarpum sensu* Błaszkowski (2012), as both species form epigeous or hypogeous sporocarps similar in size, color, and shape (see Fig. 67D–H); however, the globose spores of *C. ferrerae* are 13 μm larger, and the spore wall consists of five layers, compared to two layers in *G. macrocarpum*. In both species, swl1 reacts to Melzer’s reagent, swells in PVLG, and becomes granular; however, in *C. ferrerae*, it is thicker (5–12 μm) compared to *G*. *macrocarpum* (1–1.7 μm). Finally, the subtending hypha in *G*. *macrocarpum* is slightly wider (up to 2 μm), composed of two layers, and its color is continuous with that of the spore wall; in contrast, the subtending hypha of *C. ferrerae* consists of four layers and is discontinuous in color with respect to the spore wall (Błaszkowski 2012).

The approximately 14% dissimilarity between sequences of *Silvaspora multisubtendens* and those of *S*. *fanjingensis* and *S*. *neocaledonica* supports the recognition of a new genus, described here as *Tedersoonia*, with *T. multisubtendens* as the type species. *Silvaspora* and *Tedersoonia* are morphologically similar in the formation of solitary spores or loose aggregates, the phenotypic and histochemical properties of the spore wall, and the slight color shift in the subtending hypha compared with the spore wall (Crossay et al. 2018; Błaszkowski et al. 2021a). The distinguishing feature is the presence of two or more subtending hyphae as in *T*. *multisubtendens* (Zhong et al. 2026), a distinctive trait also shared by other species within the *Glomerales*, such as *Glomus brohultii*, *G*. *glomerulatum*, *G*. *herrerae*, and *G*. *heterosporum* (Smith and Schenck 1985; Sieverding 1987; Herrera-Peraza et al. 2003; Torres-Arias et al. 2017). These species are to be considered as *Glomus sensu* lato because of the lack of molecular data, but they may represent potential members of the newly described *Tedersoonia*. However, we refrain from proposing such transfers pending confirmation from molecular data.

Finally, our findings further suggest that glomerocarp formation may be an underrecognized trait at least at the order level. Interestingly, the discovery of the glomerocarpic *C. ferrerae* and *S. tamaulipensis* expands the number of genera in which both glomerocarpic and non-glomerocarpic strategies of spore formation occur, as in *Albocarpum* and *Rhizoglomus* (Yamato et al. 2022; Crossay et al. 2026). The scattered distribution of glomerocarpic taxa across different taxonomic groups would seem consistent with glomerocarp formation being a homoplastic trait, having arisen independently in multiple lineages (Redecker et al., 2007; Jobim et al., 2019). Alternatively, the trait could have been ancestral and later lost in some descendants, yielding the same patchy phylogenetic signature as repeated independent gain, consistent with sporocarp-like structures in Rhynie chert glomeromycotan fossils and evidence that at least one early-diverging lineage lost sporocarp formation (Krings et al. 2014; Garwood et al. 2020). However, these interpretations must be treated cautiously because the observed distribution of the trait is strongly shaped by how the material used for species descriptions is obtained. Most species are described from pot cultures initiated from single spores or spore clusters, and such cultures rarely produce glomerocarps, whereas cultures established from field-collected glomerocarps usually fail (Jobim et al. 2019; Błaszkowski et al. 2023; Crossay et al. 2026). Therefore the absence of observed glomerocarp formation in a species does not prove the species lacks the ability to form them. The case of species within the genus *Albocarpum* illustrates this methodological constraint: *A. arenaceum* was described solely from loose spore aggregates in single-spore culture, whereas *A. fulvum* and *A. leptohyphum* were described from field-collected glomerocarps, with no species yet documented to produce both forms (Crossay et al. 2026). Consequently, the currently available evidence does not allow us to determine whether glomerocarp formation is a homoplastic trait that evolved independently in multiple lineages, a symplesiomorphic trait retained from a more ancient ancestor and secondarily lost in some descendants, or even a synapomorphy that has remained undetected or unexpressed in many lineages.

## Conclusions

The two taxa described here enrich the inventory of glomerocarp-forming species and genera. The nested organization of *Sclerocystis tamaulipensis* adds a further level to the range of spore arrangements already recognized in the order, which spans solitary spores, loose and compact clusters (organized or not), and glomerocarps. The phylogenetic analysis also prompted a reorganization of *Sclerocystaceae* in the *Glomerales*, based on a conservative, cladistically grounded treatment that preserves the taxonomic utility of family rank rather than fragmenting the clade into mostly monogeneric families. Finally, two new genera are described: *Malacocystis*, to resolve the polyphyly of *Sclerocystis*, and *Tedersoonia*, to formally link the recently described *Silvaspora multisubtendens* with the previously detected environmental lineage *Glomeraceae*_gen25, similarly to the cases of *Durabilispora* and *Antiquispora*.

## Author contributions

MHP-M: Conceptualization, Data curation, Formal analysis, Investigation, Methodology, Funding acquisition, Supervision, Writing – original draft, Writing – review & editing; SS: Investigation; WW-G: Methodology, Writing – review & editing; JIF: Methodology, Writing – review & editing; DT-A: Writing – review & editing; MS-F: Methodology, Writing – review & editing; JG-J: Methodology, Writing – review & editing; DF: Writing – review & editing; LC: Writing – original draft, Writing – review & editing; FM: Conceptualization, Formal analysis, Investigation, Methodology, Supervision, Writing – original draft, Writing – review & editing.

